# Normative modeling reveals cortical thickness and cognitive features associated with cumulative cannabis exposure in adulthood

**DOI:** 10.64898/2026.12.18.775323

**Authors:** Lindsey M. Brier, Theodore D. Satterthwaite, Zhenhao Shi, Corinde E. Wiers

## Abstract

In the United States, cannabis consumption among adults has increased substantially alongside expanding legalization and growing perceptions of cannabis as a low-risk recreational and therapeutic substance. However, limited research has examined the potential effects of cannabis on brain morphology across the adult lifespan, particularly during later life when neurodegenerative processes may increase vulnerability to adverse effects. Here, we used data from the Human Connectome Project-Aging to examine substantial cannabis-using (CU) and minimal or non-cannabis-using (non-CU) adults aged 36–89 years. Using data from non-CU adults, we developed normative models of cortical thickness, subcortical volume, and cognitive performance as a function of age and sex. These models were then applied to CU adults to quantify individual-level differences from expected values as z-scores. CU adults exhibited widespread reductions in cortical thickness and poorer memory performance relative to normative expectations (p_FDR_ < 0.05). Cortical thickness reductions were more pronounced in CB1-rich cortex and were concentrated within functional networks supporting memory, attention, sensory integration, and cognitive control. Lower cortical thickness within the ventral multimodal network was significantly associated with poorer memory performance. Finally, a secondary multivariate analysis provided complementary evidence that specific spatial reductions in cortical thickness were linked to cumulative cannabis exposure (p = 0.027). Together, these findings suggest that cumulative cannabis exposure is associated with alterations in cortical structure across adulthood, particularly within CB1-rich cortical systems supporting higher-order cognitive function.

## 2. Introduction

Cannabis use among adults in the United States has increased steadily in recent years, coinciding with expanding state-level legalization and growing perceptions of cannabis as a relatively low-risk substance for recreational and therapeutic use, including for chronic pain, anxiety, and sleep^1,2^. However, despite increasing use, evidence regarding the safety and therapeutic benefits of cannabis across the adult lifespan remains limited.

Older adults, defined as those aged 65 years and older, represent one of the fastest-growing populations of new cannabis users over the past decade^3^. Nevertheless, most cannabis research has focused on adolescents and young adults, with particular emphasis on the potential effects of cannabis exposure during periods of ongoing neurodevelopment^4–7^. Consequently, substantially less is known about how cannabis use relates to brain structure and function in middle-aged and older adults, when trajectories of brain aging and age-related cognitive decline may be particularly relevant.

Studies in adolescents and young adults have reported considerable heterogeneity in associations between cannabis use and brain-related outcomes^7^. Although the ethical constraints of randomized exposure to cannabis preclude definitive causal inference, longitudinal studies provide some evidence that patterns of cannabis exposure are associated with subsequent changes in brain structure^8^ and function^9,10^. Additional sources of heterogeneity include differences in the definition and quantification of cannabis exposure, as well as the difficulty of distinguishing cannabis-related effects from normative developmental variation during a period of substantial neuroplasticity^11^. Prior studies have examined a range of outcomes, including cortical thickness^12^, functional connectivity^11^, cognitive performance^4^, and brain metabolite concentrations^13^. Overall, greater cumulative exposure, more frequent use, and earlier age of initiation have most consistently been associated with less favorable outcomes, including poorer cognitive performance^4^, reduced cortical thickness^12^, alterations in functional network organization^11^, and decreased expression of various consequential neurometabolites^13^. These findings have contributed to the hypothesis that similar adverse effects may occur in adults; however, evidence in adult populations remains comparatively limited and conflicting.

Preclinical studies further suggest that the effects of cannabis may depend on age. Δ9-tetrahydrocannabinol (THC), the primary psychoactive constituent of cannabis, exerts its effects in part through partial agonism of the cannabinoid type 1 (CB1) receptor, which is highly expressed throughout the central nervous system^14^. For example, in young mice, chronic THC exposure results in deficits in working memory. In contrast, chronic administration of low-dose THC in older mice has been reported to preserve memory performance and hippocampal synaptic density relative to age-matched controls^15^. One proposed molecular explanation is an age-related mismatch between CB1 receptor expression and downstream G-protein-coupled signaling that may be partially normalized by chronic CB1 activation, thereby preserving neural function. Together, these findings raise the possibility that cannabis may have age-dependent effects on the brain, with the balance between potential risk and resilience differing across the lifespan^16^. Whether such mechanisms translate to human cannabis exposure, however, remains unknown.

To date, two major studies have examined associations between cannabis use and brain morphology in large adult samples. Using different subsets of data from the UK Biobank, one study reported associations between cannabis use and reductions in global brain volumes^17^, whereas another found relative preservation of cortical thickness and subcortical volumes^18^. These apparently divergent findings may reflect different biological questions but are also subject to differences in covariate selection, including adjustment for sex, other substance use, and socioeconomic factors, as well as differences in the operationalization of cannabis exposure. In addition, most prior analyses have relied on general linear models, which may not adequately capture the nonlinear trajectories that characterize brain morphology across adulthood^19^. Finally, although prior studies have examined differences between regions broadly categorized as CB1-rich versus CB1-poor, the relationship between cannabis-associated morphological variation and a spatial map of CB1 receptor expression has not been directly examined.

Here, we address these limitations using a generalized additive model (GAM) approach to construct normative trajectories of brain morphology across adulthood in individuals who have minimally or do not use cannabis^20^. Using data from the Human Connectome Project-Aging (HCP-A)^21,22^, we modeled age-related trajectories of cortical morphology across adulthood separately by sex and then quantified the extent to which cannabis users deviated from these normative trajectories; these multivariate patterns were also summarized using machine learning methods. We subsequently tested whether cannabis use burden was associated with these morphological deviations while accounting for covariates representing physical health, socioeconomic factors, and other substance use. Finally, we examined whether cannabis-associated morphological deviations were related to cognitive performance and spatial variation in CB1 receptor expression. We hypothesized that greater cannabis exposure would be associated with greater deviation from normative cortical aging trajectories, particularly in regions with higher CB1 receptor expression, and that these morphological deviations would be associated with poorer memory performance. Overall, our findings suggest that cannabis use is associated with reduced cortical thickness in adulthood, with the strongest associations occurring in CB1-rich cortical regions, and that these morphological differences are related to memory-based cognitive performance.

## 3. Methods

### Participants and Human Connectome Project-Aging

Participants were selected from Release #2 of the Aging Adult Brain Connectome dataset as part of the Human Connectome Project-Aging (HCP-A), updated as of January 2026. The present analysis included all participants with magnetic resonance imaging (MRI) data available from the first study visit, resulting in 1,162 participants, including 1,105 participants classified as non-cannabis users (non-CU) and 57 participants classified as cannabis users (CU). Missing data removed 42 subjects from the non-CU group only, rendering a total of 1,063 non-CU subjects analyzed. Only data from the first visit were included because this visit included a detailed assessment of lifetime and recent substance use that was not consistently repeated at subsequent follow-up visits. All participants were consented and approved in accordance with the Internal Review Board requirements at Washington University in St. Louis.

The non-CU group had average age of 61.4 years (standard deviation 15.57 years) and was 58% female, the CU group had an average age of 53.04 years (standard deviation 11.86 years) and was 37% female.

Remaining relevant covariates are summarized in **Supplementary Table 1**. Detailed inclusion and exclusion criteria for the HCP-A cohort have been described previously^21^.

### Quantification of Cannabis Exposure

The primary objective of the present study was to examine associations between cannabis exposure and brain morphology while minimizing the potential influence of remote or experimental lifetime cannabis use.

Accordingly, rather than defining cannabis use solely on the basis of lifetime use, we developed a continuous cannabis exposure metric intended to capture both the frequency and duration of cannabis use while accounting for recency of use, which is an approach used elsewhere to quantify alcohol and tobacco use^23^.

For each participant, cannabis exposure was calculated as:

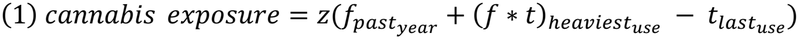

where 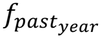 represents the number of times cannabis was used during the past year, 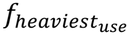 represents the number of times cannabis was used during the period of heaviest cannabis use, 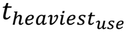 represents the duration of the period of heaviest use in years, and 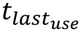 represents the number of years since the subject last used cannabis. The resulting exposure metric was standardized across the entire sample. The distribution of cannabis exposure by subject age is shown in **Supplementary Figure 1A**.

Subjects with cannabis exposure values above zero were classified as CU, whereas participants with values below or equal to zero were classified as non-CU. This approach was intended to distinguish participants with relatively substantial and/or recent cannabis exposure from those with limited, experimental, or remote exposure.

### Memory and Attention Phenotypes

Cognitive measures were obtained from the NIH Toolbox and included measures of memory (list sorting working memory task) and attention (Flanker inhibitory control and attention test). Scores were mean-centered prior to analysis and non-CU subjects were used to create the normative model with deviations in attention or memory performance in the CU group quantified as z-scores.

### Imaging-Derived Phenotypes

The present study examined two classes of imaging-derived phenotypes (IDPs); cortical thickness and subcortical volume. Imaging phenotypes were derived using processing pipelines developed and validated by the Human Connectome Project^24^ and are publicly available through the BALSA database maintained by Washington University in St. Louis.

Cortical thickness measures were reported for 360 regions of interest (ROIs), as defined by the Glasser Human Connectome Project multimodal parcellation atlas^25^. Cortical ROIs were subsequently grouped into the 13 functional networks defined by the Cole-Anticevic brain network parcellation^26^, and mean cortical thickness was calculated within each network. Subcortical volume measures were calculated by an automated segmentation process in FreeSurfer and available in the same BALSA database for individual anatomical structures in the left and right hemispheres. For the present analyses, bilateral subcortical volumes were averaged across hemispheres.

### Generalized Additive Model Normative Modeling

Normative models of brain morphology and cognitive performance were generated using generalized additive models (GAMs) in RStudio (mgcv package, version 2026.05.0+218). A separate GAM was constructed for each of the 13 functional cortical networks, memory and attention tasks, and each subcortical structure. Models were trained exclusively in the non-CU group to establish normative relationships between age, sex, and each imaging or behavioral phenotype. Individual deviations from the normative model were expressed as standardized residuals (z-scores), with positive and negative values indicating greater or lesser values than expected given the subject’s age and sex, respectively.

To assess the stability of the normative models and minimize the potential influence of individual participants on model estimation, 10-fold cross-validation was performed within the non-CU group. For each fold, the normative model was trained on 90% of the non-CU participants and applied to the held-out 10%. The resulting z-scores were then evaluated across the 13 cortical functional networks. Across cross-validation folds, the normative z-scores demonstrated a mean approximately equal to 0 and a standard deviation approximately equal to 1, indicating appropriate calibration of the normative models (**Supplementary Table 2**). This same 10-fold method was used to calculate z-score deviations within the non-CU group, so that individual subjects were not scored against a model trained with that same subject’s data. Z-score deviations within the CU group were determined against a normative model trained on all non-CU participants.

Following prior studies examining associations between substance use and brain morphology, covariates representing demographic characteristics, physical health, socioeconomic factors, and exposure to other substances were included in the statistical models^23^. Age and sex were incorporated into the generalized additive models, as described above. Body mass index (BMI) and education level were included as additional covariates in subsequent analyses. We sought to disambiguate cannabis exposure from other substances like alcohol and tobacco. Specifically, as defined elsewhere^23^, alcohol and tobacco exposure were quantified using cumulative exposure measures analogous to the cannabis exposure metric.

Alcohol exposure was calculated as:

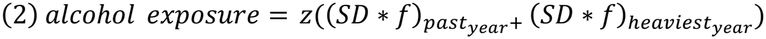

where *SD* represents the number of standard drinks consumed per day and *f* represents the duration of the corresponding exposure period. A standard drink was defined according to conventional U.S. definitions as a 12-oz beer containing approximately 5% alcohol by volume, a 5-oz glass of wine containing approximately 12% alcohol by volume, or 1.5 oz of distilled spirits containing approximately 40% alcohol by volume.

Tobacco exposure was calculated as:

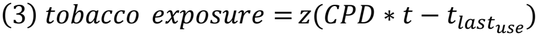

where *CPD* represents cigarettes smoked per day, *t* represents duration of tobacco use in years, and 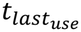 represents the number of years since the subject last smoked.

For analyses involving volumetric brain measures, intracranial volume (ICV) was additionally included as a covariate.

### Support Vector Regression

Support vector regression (SVR) was used to determine whether multivariate patterns of cortical thickness deviation across the 13 functional networks were associated with continuous cannabis exposure. Analyses were restricted to the CU group (N=57). The 13 network-level cortical thickness z-scores per subject were used to explain the variance found in the cannabis exposure variable. The support vector machine was trained across 5 folds with 100 repeats and a linear SVR was fit using prespecified box constraint (C=1) and epsilon-insensitive loss parameters (∈=0.1) and the resultant cannabis exposure approximations were correlated with the observed values. The resultant SVR features were Haufe-transformed to represent the weight each network contributed to the cannabis exposure approximation, with sign of the weight indicating directionality of the effect^27^.

### CB1 Receptor PET Atlas

To investigate whether regional associations between cannabis exposure and cortical morphology were related to the spatial distribution of CB1 receptors, a publicly available positron emission tomography (PET) atlas was obtained through neuromaps^28^. The atlas was generated using [^18^F]FMPEP-d2, a radioligand used to quantify CB1 receptor availability, and provided a voxelwise measure of CB1 receptor distribution^29^.

The Glasser cortical atlas and automatic subcortical segmentation was transformed into the same spatial framework as the PET atlas and CB1 values were mapped on to each of the 360 Glasser parcels (**Supplementary Figure 1B**) and subcortical structures. Mean CB1 receptor signal was calculated for each parcel/network/subcortical structure (**Supplementary Figures 2A-C**) to generate a measure of CB1 receptor availability. These values indicated rich ubiquitous expression of CB1 throughout cortex, with exponential differences in CB1 receptor expression within the top and bottom 5% of parcels (**Supplementary Figure 2A**). In addition to the network-based approach described above, these parcels were categorized as “CB1-rich” and “CB1-poor” and normative modeling was used to directly compare the effects of CU on cortical thickness.

## 4. Results

### a. CU is associated with reduced cortical thickness in CB1-rich regions

Generalized additive models were used to characterize normative trajectories of cortical thickness as a function of age and sex in non-CU adults within “CB1-rich” and “CB1-poor” regions (**Supplementary Figures 3 A–B**). These models were then applied to non-CU and CU adults to estimate expected cortical thickness based on age and sex alone, with deviations from the normative trajectory quantified as z-scores.

The distribution of cortical thickness z-scores in CB1-rich cortex demonstrated significant negative deviations in CU adults compared with non-CU adults. In contrast, this finding was not present in CB1-poor cortex (**Figure 1A**). The spatial distribution of absolute z-score deviations across CB1-rich regions localized in frontal, parietal, and occipital cortices (**Figure 1B**), while CB1-poor regions localized to medial and ventral cortical surfaces (**Figure 1C**).

**Figure 1:**
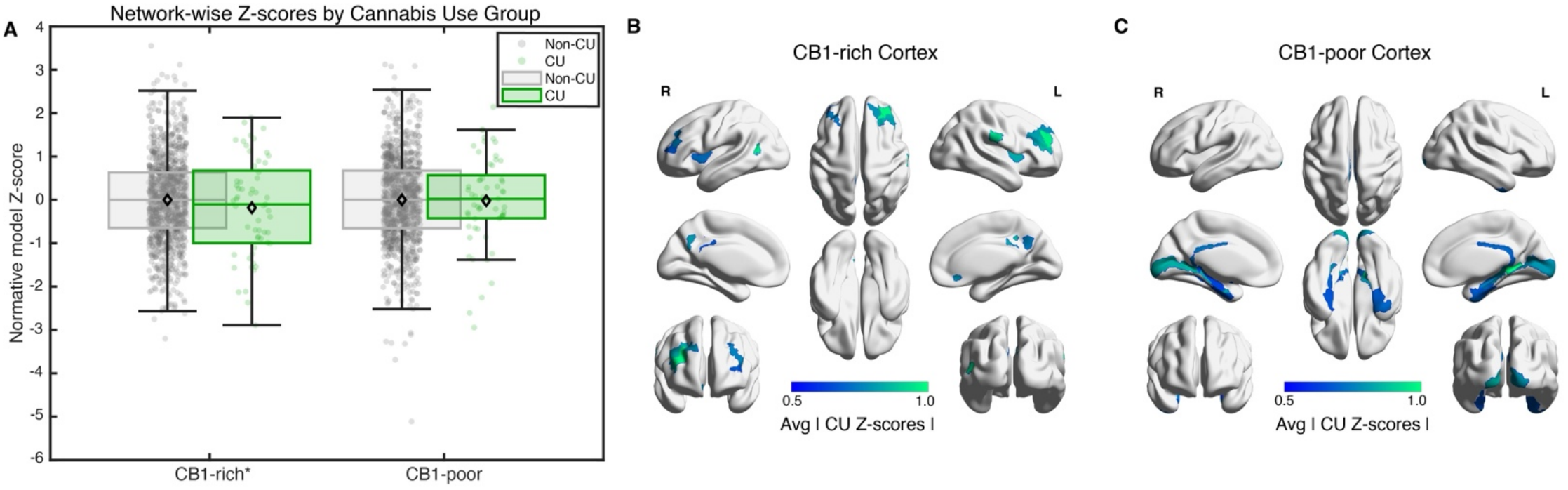
Normative modeling of cortical thickness highlights cannabis associated deviations are more pronounced in CB1-rich regions. A) Individual z-score deviations in CB1-rich and CB1-poor cortical regions in cannabis and non-cannabis users. Boxplot middle bar represents the median, with edges of the box representing upper and lower quartile, with whiskers representing maximum and minimum values not considered outliers. Black diamonds represent the mean. Cannabis exposure was a significant modulator of cortical thickness in CB1-rich regions, but not CB1-poor regions (*β*=−0.097, ΔR^2^=0.96%, p=0.00098 and *β*= −0.055, ΔR^2^=0.31%, p=0.061, respectively). Average absolute value of CU z-score deviations plotted within brain regions that fall within B) 5^th^ and C) 95^th^ percentile CB1 receptor densities.

### b. CU is associated with reduced cortical thickness across multiple functional networks

The normative modeling framework was subsequently applied to cortical thickness averaged within 13 functional networks. Normative models were trained in non-CU adults and applied to non-CU and CU adults, with cortical thickness deviations quantified as age- and sex-adjusted z-scores. CU was significantly associated with decreased cortical thickness in the visual, language, frontoparietal, default mode, and ventral multimodal networks (**Figures 2 A-B**; *β*, R^2^, and p-values in **Table 1**; significance determined using p_FDR_).

**Figure 2:**
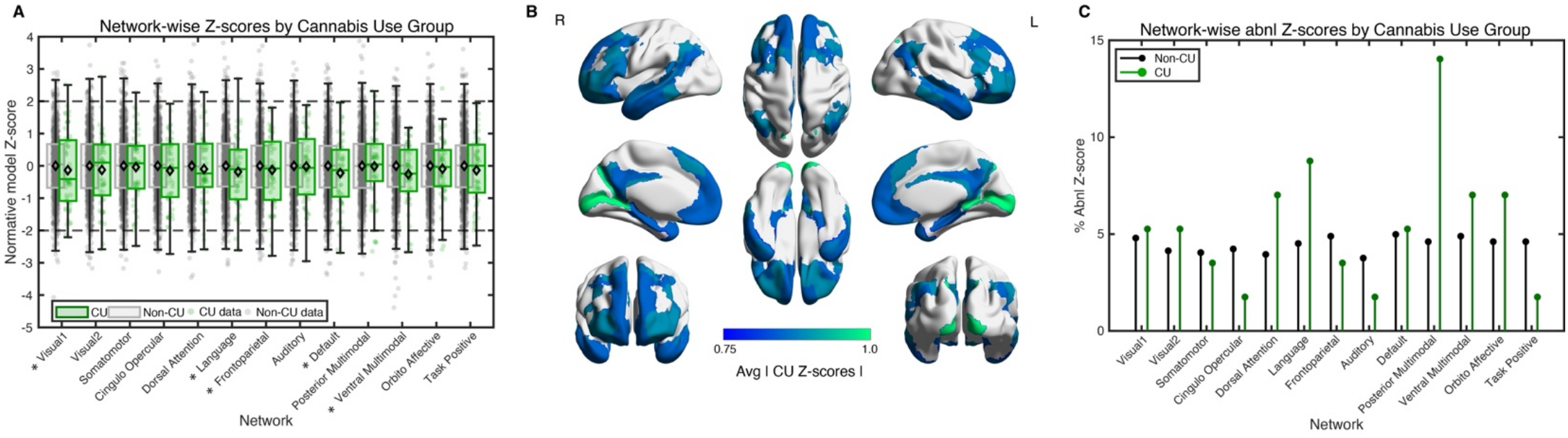
Normative modeling across 13 functional networks reveals significant cortical thickness deviations in visual, language, frontoparietal, default, and ventral multimodal networks. A) Individual z-score deviations in each network in cannabis and non-cannabis users. Boxplot middle bar represents the median, with edges of the box representing upper and lower quartile, with whiskers representing maximum and minimum values not considered outliers. Black diamonds represent the mean. Dashed lines at z=2/-2 indicate cutoffs for large z-score deviations (false positive rate of 2.5% at each tail). Cannabis exposure was a significant modulator of cortical thickness in regions marked * (*β*, ΔR^2^, p-values in Table 1). B) Spatial mapping of average absolute value CU z-score deviations within visual, language, frontoparietal, default, and ventral multimodal networks. C) Percent of large z-score deviations in cannabis and non-cannabis users across networks.

**Table 1:** Cannabis exposure *β*, ΔR^2^, and p-value modeling cortical thickness in each network. Significant p-values are those that survive FDR correction for multiple comparisons and are marked by *.

| **Functional Network** | **CT *β*** | **CT p** | Δ**R<sup>2</sup>** |
|---|---|---|---|
| *\*Visual 1* | *-0.072* | *0.016* | *0.52%* |
| Visual 2 | -0.053 | 0.07 | 0.29% |
| Somatomotor | -0.045 | 0.13 | 0.21% |
| Cingulo Opercular | -0.061 | 0.038 | 0.38% |
| Dorsal Attention | -0.055 | 0.06 | 0.31% |
| *\*Language* | *-0.091* | *0.002* | *0.85%* |
| *\*Frontoparietal* | *-0.07* | *0.017* | *0.50%* |
| Auditory | -0.053 | 0.07 | 0.29% |
| *\*Default* | *-0.077* | *0.0087* | *0.61%* |
| Posterior Multimodal | -0.056 | 0.057 | 0.32% |
| *\*Ventral Multimodal* | *-0.095* | *0.0012* | *0.93%* |
| Orbito Affective | -0.0082 | 0.78 | 0.01% |
| Task Positive | -0.065 | 0.027 | 0.44% |

To characterize the prevalence of large individual-level deviations, we calculated the proportion of subjects with absolute z-scores >2 within each functional network, corresponding to a false discovery rate of 0.025 in each tail. The posterior multimodal network demonstrated the greatest proportion of large deviations, approximately three times the expected false discovery rate (**Figure 2C**).

Applying the same normative modeling framework to subcortical volumes did not identify any subcortical structure in which CU was significantly associated with volume deviations (**Supplementary Table 3**).

To determine multivariate cortical associations with cannabis exposure, a support vector regression model was trained using network-level z-score deviations among CU subjects to approximate cumulative cannabis exposure. Network-level brain features approximated cumulative CU exposure with an out-of-sample correlation of *r* = 0.25 (*p* = 0.027; 1,000 permutations; **Figure 3A**). The greatest model weights were observed in the language and ventral multimodal networks, consistent with the regions demonstrating significant associations with CU in the normative analyses (**Figure 3B**).

**Figure 3:**
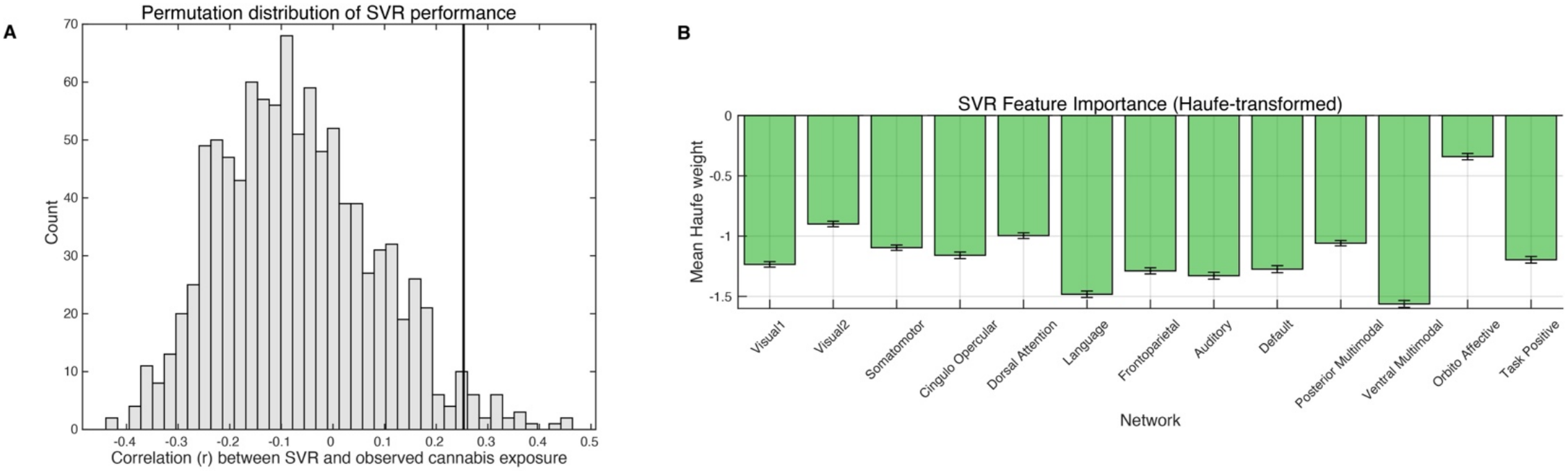
A multivariate pattern of cortical thickness changes approximates lifetime cannabis exposure in cannabis users. A) Histogram distribution displaying the correlation values between SVR-produced and observed cannabis exposure in 1,000 permutations. The vertical black line represents the observed correlation of 0.253. B) Mean Haufe-transformed weights by network with error bars representing 95% confidence intervals. These weights were used by SVR to approximate cannabis exposure in cannabis users (p=0.027).

### c. Ventral multimodal cortical thickness is associated with memory performance in CU

Normative models were generated for NIH memory and attention task performance in non-CU adults and applied to non-CU and CU adults to quantify age- and sex-adjusted deviations in task performance. Among the functional networks in which CU was significantly associated with cortical thickness, the frontoparietal, default mode, and ventral multimodal networks have previously been implicated in memory and attention processes^30^.

We therefore examined whether cortical thickness deviations within these networks, together with cumulative cannabis exposure, were associated with memory and attention performance. Ventral multimodal network thickness was significantly associated with memory performance (p_FDR_ < 0.05), and cumulative cannabis exposure significantly interacted with ventral multimodal cortical thickness in predicting memory performance (p_FDR_ < 0.05), whereas no significant associations were observed for the other network-level measures (**Table 2)**.

**Table 2:** Normative modeling of behavioral performance indicates ventral multimodal network as a significant modulator of z-score deviations on memory tasks. Normative modeling of memory and attention tasks using brain regions, cannabis exposure, or interactions to model. *β*, ΔR^2^, and p-values for each variable with significant ones that survive FDR correction marked by *.

| **Brain region** | **Memory *β*** | **Memory p** | Δ**R<sup>2</sup>** | **Attention *β*** | **Attention p** | Δ**R<sup>2</sup>** |
|---|---|---|---|---|---|---|
| Cannabis exposure | 0.078 | 0.037 | 0.37% | 0.055 | 0.13 | 0.19% |
| Default | 0.11 | 0.082 | 0.26% | 0.12 | 0.06 | 0.3% |
| *\*Ventral multimodal* | *-0.093* | *0.012* | *0.54%* | 0.025 | 0.48 | 0.04% |
| Frontoparietal | -0.06 | 0.31 | 0.09% | -0.075 | 0.2 | 0.14% |
| Cannabis exposure*Default | -0.012 | 0.86 | 0.003% | 0.11 | 0.13 | 0.19% |
| *\*Cannabis exposure\*Ventral multimodal* | *0.1* | *0.011* | *0.55%* | 0.011 | 0.78 | 0.007% |
| Cannabis exposure*Frontoparietal | 0.02 | 0.77 | 0.007% | -0.077 | 0.26 | 0.11% |

## 5. Discussion

Cannabis use (CU) is increasing among adults in the United States, yet its potential effects on brain structure across adulthood and aging remain incompletely understood. Using data from the Human Connectome Project-Aging (HCP-A), we applied normative modeling to characterize age-related trajectories of cortical thickness and memory performance and identify deviations associated with cumulative CU. Greater cumulative CU was associated with reduced cortical thickness in the frontoparietal, default mode, ventral multimodal, language, and visual networks, with stronger associations in CB1-rich than CB1-poor cortical regions. Within the ventral multimodal network, cortical thickness was associated with memory performance and interacted with cumulative CU. Complementary support vector regression (SVR) analyses further demonstrated that multivariate deviations from normative cortical thickness trajectories were associated with cumulative exposure. Together, these findings suggest that CU is associated with distributed cortical structural differences across adulthood, particularly within networks supporting higher-order cognitive functions.

### Cortical structure and functional networks associated with cumulative cannabis use

Previous studies examining CU and brain morphology have largely relied on conventional linear models of neuroimaging outcomes^17,18^. By using generalized additive models (GAMs), the present study accounts for nonlinear age-related changes in cortical thickness and quantifies individual deviations from age- and sex-specific normative trajectories^20^. Furthermore, our continuous measure of cumulative CU incorporates multiple dimensions of exposure, including age of initiation, frequency, duration, and recency of use^23^. Although this approach provides greater exposure resolution than binary classifications, retrospective self-report remains vulnerable to recall error and uncertainty in estimating dose and potency.

After adjustment for physical health, socioeconomic factors, and other substance use, cumulative CU was associated with reduced cortical thickness across five functional networks. These associations were modest in magnitude but consistent with broader evidence linking adult CU to differences in attention, cognition^4^, mood, and behavioral control^5^. The default mode network (DMN) has emerged as a recurring focus of cannabis-related neurobiological differences^31^. Previous work from our group found increased functional coupling within the DMN among adults reporting CU, consistent with reduced network segregation^32^, which has been associated with poorer attention and episodic memory^33,34^. The present findings extend this work by identifying structural differences in the DMN associated with cumulative exposure. Similarly, the ventral multimodal network integrates information across sensory and language systems and contributes to contextual and mnemonic processing^35^. Its convergence with the language and visual network findings is notable given the association between ventral multimodal cortical thickness and memory. Finally, the frontoparietal network supports executive control and goal-directed behavior^36^. Collectively, the distribution of cortical findings across these networks may reflect effects of CU on systems that support cognitive integration, memory, attention, and behavioral control rather than a nonspecific reduction in cortical thickness.

### Relationship to CB1 receptor distribution

The stronger association between CU and cortical thickness in CB1-rich regions provides a potential neurobiological framework for these findings. CB1 receptors are highly expressed throughout the cerebral cortex^37^, and THC produces its primary psychoactive effects through partial agonism at these receptors^14^. The greater cortical thickness differences observed in CB1-rich relative to CB1-poor regions are therefore consistent with the possibility that repeated THC exposure preferentially affects receptor-dense cortical systems. However, receptor distribution alone cannot establish the underlying mechanism, and these cross-sectional findings cannot determine whether CB1 signaling mediates the observed structural differences.

### Subcortical findings and individual heterogeneity

In contrast to the cortical findings, cumulative CU was not significantly associated with the volume of the examined subcortical structures, although amygdala volume showed a nonsignificant trend. This contrasts with preclinical evidence implicating the hippocampus^15^ and human studies reporting subcortical differences associated with CU^18^. One potential explanation is the greater CB1 receptor expression observed in cortex relative to subcortical structures. If some of the observed cortical associations are mediated by repeated stimulation of CB1 receptors, lower receptor expression in subcortical regions could result in weaker detectable effects. Further, studies reporting distinct subcortical alterations have generally focused either on the hippocampus alone^15^, thereby reducing the multiple-comparisons burden, or on CB1-dense structures^18^ without directly evaluating these findings against objective markers of CB1 expression. Additionally, the HCP-A cohort was initially assessed during a period when cannabis availability and product potency differed from contemporary patterns of use^38,39^. Differences in imaging protocols, processing pipelines, and exposure characterization further complicate comparisons across studies^40,41^. Replication in contemporary cohorts with detailed assessments of cannabis products and THC exposure is therefore warranted.

Importantly, individual normative deviations were heterogeneous. The proportion of CU participants with absolute normative z-scores exceeding 2 was approximately two- to threefold higher than expected in the language and posterior multimodal networks, respectively, whereas some networks showed fewer extreme scores than expected. Because this analysis captures deviations in both directions, these findings do not indicate uniformly reduced cortical thickness. Instead, they suggest variability in the relationship between CU and cortical morphology which may result from pre-existing brain characteristics, individual susceptibility, or neurobiological adaptation.

### Relationship between cortical morphology and cognition

The association between ventral multimodal cortical thickness and memory performance provides a functional correlate of the structural findings. The interaction between cumulative CU and cortical thickness suggests that the relationship between brain structure and memory may vary with exposure. However, structural differences do not necessarily indicate behavioral impairment, and their cognitive consequences may depend on distributed network integrity, cognitive reserve, and compensatory mechanisms. The present findings therefore support a model in which cumulative CU is associated with alterations in cortical systems that are relevant to cognition, while also emphasizing that structural differences alone do not establish cognitive impairment.

### Multivariate modeling

SVR provided complementary evidence that CU-associated cortical differences extend across multiple functional networks. The strongest contributions arose from networks that also demonstrated significant associations in the normative analyses, supporting convergence between univariate and multivariate approaches. Although the magnitude of the association was modest, this result suggests that distributed deviations from normative cortical trajectories contain information related to cumulative exposure. The limited strength of this relationship is consistent with the substantial variability in cortical structure deviations associated with cannabis exposure as described above.

### Strengths, limitations, and conclusions

This study has several strengths, including the use of normative modeling to account for nonlinear age-related trajectories, a continuous measure of cumulative CU, adjustment for multiple potential confounders, and complementary multivariate analyses. However, the cross-sectional observational design precludes causal inference. The observed differences may reflect consequences of cannabis exposure, pre-existing characteristics associated with CU, or reciprocal relationships between these processes. Residual confounding remains possible, and the relatively small CU sample limits power, particularly for interaction analyses and characterization of individual variability.

Generalizability is also limited by the historical characteristics of the HCP-A cohort and the reliance on retrospective self-report. The cumulative exposure measure cannot fully capture THC dose, product potency, cannabidiol content, or route of administration. Consequently, these findings may not generalize directly to contemporary users of high-potency products. Future studies incorporating detailed exposure measures, objective biomarkers where available, and longitudinal neuroimaging will be important for clarifying these associations.

In conclusion, cumulative CU was associated with distributed cortical thickness differences across adulthood, particularly within CB1-rich regions and networks supporting higher-order cognition. The convergence of normative and multivariate analyses, together with the association between ventral multimodal cortical thickness and memory, supports further investigation of the relationship between cannabis exposure, cortical morphology, and cognitive aging. Longitudinal studies will be essential to establish the directionality, clinical significance, and potential long-term implications of these findings.

## 5. Acknowledgements

This work was supported by the following National Institutes of Health grants: R25MH119043 (LMB), R01MH113550 (TDS), K01DA051709 (ZS), AA031088 (CEW), AA031337 (CEW), and AA031570 (CEW).

Research reported in this publication was supported by the National Institute on Aging of the National Institutes of Health under Award Number U01AG052564 and by funds provided by the McDonnell Center for Systems Neuroscience at Washington University in St. Louis. The HCP-Aging 2.0 Release data used in this report came from DOI: 10.15154/1520707.

## 6. Author Contributions

LMB is responsible for conceptualization, methodology, analysis, and writing the manuscript. TDS, ZS, and CEW are responsible for conceptualization, methodology, and writing the manuscript.

