## Supplemental Data for "Normative modeling reveals cortical thickness and cognitive features associated with cumulative cannabis exposure in adulthood"

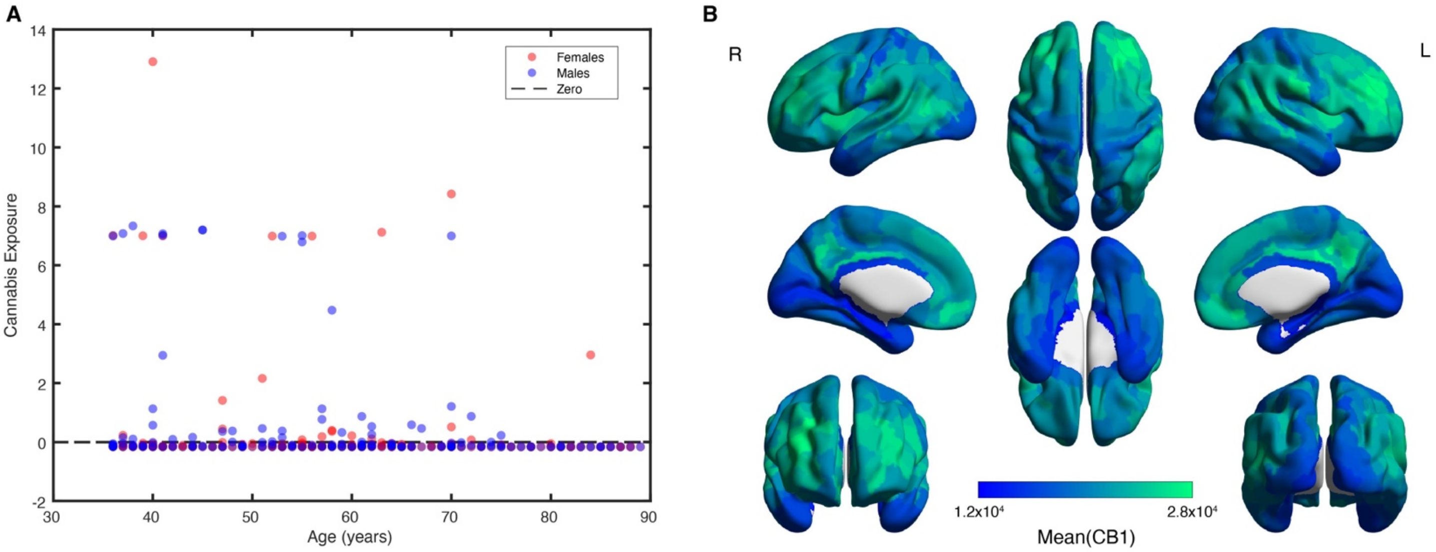


**Supplementary Figure 1: Cannabis use in HCP-A population and CB1 receptor densities in a publicly available [$^{18}F$] FMPEP-d2 atlas.** A) Cannabis exposure variable in all subjects by age. Horizontal line thresholds at zero with values above being categorized as cannabis users and values at or below being non-users. B) Mean CB1 receptors per parcel in the Glasser 360 atlas, mapped spatially.

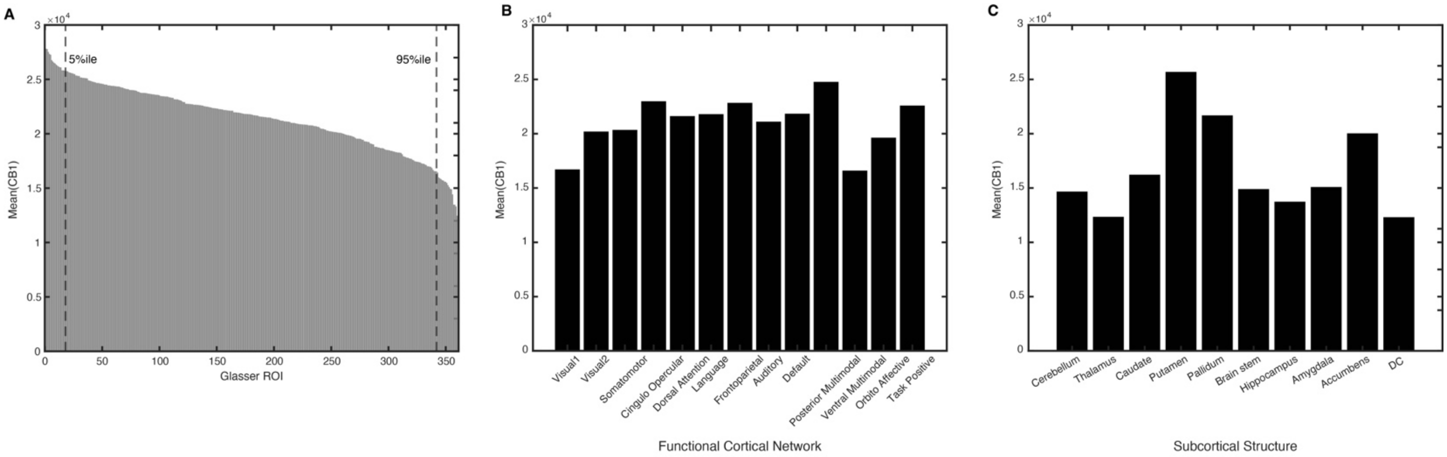


**Supplementary Figure 2: Average CB1 densities by parcel/network/subcortical structure.** A) Mean CB1 receptors per parcel in the Glasser 360 atlas, arranged most to least dense. Vertical lines designate 5th and $95^{th}$ percentiles (18 ROIs each). B) Mean CB1 receptors per functional cortical network and C) Mean CB1 receptors per subcortical structure.

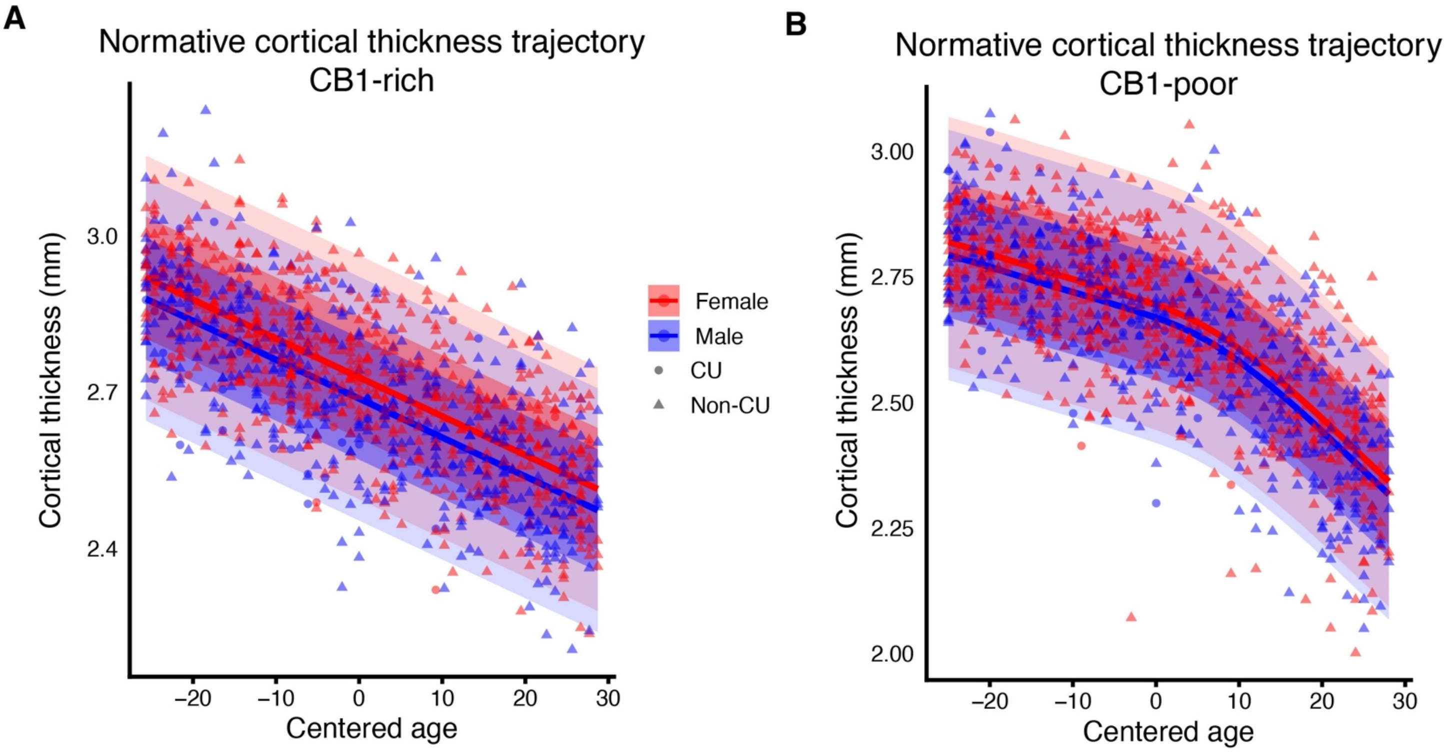



**Supplementary Figure 3: Normative modeling in CB1-rich and CB-1 poor cortex.** Normative cortical thickness trajectory produced from adults without cannabis use. Solid lines represent mean trajectory with darker highlights representing +/- 1 standard deviation and lighter highlights representing +/- 2 standard deviations in males (blue) and females (red). A) Normative model and individual subject deviation scores in the top 5% CB1 dense cortical regions and b) bottom 5% CB1 dense cortical regions. Centered age = 61.

**Supplementary Table 1: Subject demographics and co-variate inclusion.**

| Mean (StD) | CU | Non-CU |
| --- | --- | --- |
| **Age, years** | 53 (11.9) | 61.4 (15.6) |
| **Sex %F** | 37% | 58% |
| **Cannabis exposure** | 3 (3.4) | -0.2 (0) |
| **Alcohol exposure** | 0 (0) | 0 (1) |
| **Tobacco exposure** | 0.1 (1.3) | 0 (1) |
| **Education, years** | 16.8 (2.1) | 17.5 (2.3) |

| | | |
|---|---|---|
| **BMI** | 27.2 (4.8) | 27.1 (5.1) |

**Supplementary Table 2: 10-fold cross validation of the normative model for cortical thickness in non-cannabis users.** Average and standard deviation z-score deviations and average $R^2$ across 10-folds using non-CU subjects for each functional network.

| Functional Network | Mean $R^2$ | Mean Z | SD Z |
|---|---|---|---|
| Visual 1 | 0.551 | -0.0002 | 1.007 |
| Visual 2 | 0.540 | -0.0000 | 1.009 |
| Somatomotor | 0.619 | -0.0004 | 1.003 |
| Cingulo Opercular | 0.639 | -0.0004 | 1.007 |
| Dorsal Attention | 0.582 | -0.0007 | 1.005 |
| Language | 0.637 | -0.0005 | 1.005 |
| Frontoparietal | 0.596 | -0.0003 | 1.005 |
| Auditory | 0.602 | 0.0001 | 1.006 |
| Default | 0.544 | 0.0003 | 1.003 |
| Posterior Multimodal | 0.554 | 0.0000 | 1.009 |
| Ventral Multimodal | 0.409 | -0.0003 | 1.008 |
| Orbito Affective | 0.315 | -0.0003 | 1.008 |
| Task Positive | 0.652 | 0.0002 | 1.004 |

**Supplementary Table 3: Cannabis exposure $\beta$, $\Delta R^2$, and p-value modeling subcortical volumes.** No p-values reached significance after FDR correction.

| **Subcortical structure** | **Volume $\beta$** | **Volume p** | $\Delta R^2$ |
| --- | --- | --- | --- |
| Cerebellum | 0.019 | 0.94 | 0% |
| Thalamus | -0.029 | 0.28 | 0.09% |
| Caudate | -0.0038 | 0.89 | 0% |
| Putamen | 0.018 | 0.52 | 0.04% |
| Pallidum | -0.026 | 0.35 | 0.07% |
| Brain stem | 0.0023 | 0.93 | 0% |
| Hippocampus | -0.034 | 0.22 | 0.12% |
| Amygdala | -0.055 | 0.049 | 0.32% |
| Accumbens | -0.031 | 0.29 | 0.1% |
| Ventral DC | -0.044 | 0.11 | 0.2% |
